# Phase atlas geometry of reaction-diffusion systems underlies cell polarity transitions

**DOI:** 10.64898/2026.11.30.770124

**Authors:** Wen-Han Wang, Jean-Baptiste Saulnier, Clara Hinds, Ian Shenyen Hsu, Kuan-yu Lin, Jian-geng Chiou

## Abstract

Cell polarity is a fundamental process driving growth and morphogenesis. Diverse cell polarity modes, such as monopolar, bipolar, oscillation, and the transition between them, together manifest complex non-linear dynamics. These dynamics are well described by partial differential equations (PDEs) but difficult to understand analytically. Here, we use the *Myxococcus xanthus* and the fission yeast polarity systems to demonstrate how complex PDE dynamics are organized around a simpler underlying structure, which we call *the phase atlas*. The phase atlas is a limited set of phase planes. Polarity dynamics typically evolve close to these phase planes following diffusional fluxes, but can also transition between them as polarity modes switch. We demonstrate how the phase atlas underlies complex fission yeast polarity dynamics and can conceptually explain apical and side branching in filamentous fungi. The phase atlas is thus a unifying principle that organizes polarity dynamics in a broad range of cells.

## 1 Introduction

Cell polarity originates from the heterogeneous distribution of proteins that directs morphological changes. In a rod-shaped cell, for instance, proteins can localize to one pole (monopolar), both poles (bipolar), or oscillate between the poles. These polarity sites then recruit additional proteins that drive downstream processes. For example, the *E. coli* MinCDE system oscillates between poles to ensure cell division occurs at the center^1,2^; the PAR protein system defines the anterior-posterior axis of the *C. elegans* zygote^3^; bacterial motility systems dictate the direction of migration^4^; the Cdc42/Rac/Rho polarity system directs eukaryotic cell migration, growth towards one or multiple directions, and specialized interaction with neighboring cells^5,6^. These polarity machineries are often described by Mass-Conserving Reaction-Diffusion (MCRD) models^7,8^. On the fast timescale of polarity dynamics, reactions convert each protein between a membrane-bound form and a cytosolic form, while synthesis and degradation are negligible^7^. These reactions often involve positive feedback which triggers polarity establishment, while diffusion redistributes the cytosolic proteins and concentrates them at polarity sites^9^. These polarity sites compete or equalize to reach the final number of polarity sites^10^. Additional negative feedback enables oscillatory dynamics, further complicating polarity transitions. Reaction-diffusion systems that govern these nonlinear dynamical transitions are partial differential equations (PDEs) that are difficult to understand analytically^11–13^.

Prior studies have modeled polarity dynamics by using ordinary differential equations (ODEs) to describe the time evolution of protein concentrations at prescribed polarity sites, connected through the cytosol, which is either well-mixed^14–16^ or described with explicit diffusion^17–19^. In these models, the location of the polarity sites are fixed in advance, so they are intrinsically limited to the morphology of the wildtype cell that they target. However, ODEs can be interpreted analytically with the use of dynamical systems methods, offering an advantage over PDE models. Brauns et al.^20^ proposed a method for reducing a PDE reaction-diffusion system to a system of ODEs, thus permitting the use of dynamical systems methods to understand the dynamics of PDEs. Approximating a cell as two well-mixed compartments coupled by cytosolic diffusion, they showed that the reduced system retained the basic dynamics of interest. Their method shows the relative concentrations of proteins in each compartment on a phase plane, allowing for an intuitive interpretation of the underlying dynamics. However, in this reduction, as in the models above, the shape and position of the polarity peaks are lost. As a result, in certain biologically relevant regimes, this ODE approximation does not accurately describe the dynamics shown in a spatially extended PDE model. Despite their limitations, these reduced models succeeded in qualitatively recapitulating certain polarity modes in real cells. This indicates that cell polarity dynamics may be organized around a simpler, underlying dynamical structure.

In this work, we show that a limited set of diffusion-driven phase planes, which we call the phase atlas, organizes the PDE dynamics. Instead of two well-mixed half-cells, we assume quasi-steady states as an equilibrium between reaction and local diffusion in each half, thus preserving the spatial features that previous reduced models omit. The phase atlas accurately predicts the monopolar and oscillation dynamics of a *Myxococcus xanthus* and a fission yeast polarity model and elucidates the nature of polarity transitions at multiple scales.

## 2 Results

### 2.1 Mass-Conserved Reaction-Diffusion models for distinct polarity systems share essential features

We consider the polarity systems of two organisms, the bacterium *M. xanthus* and the fission yeast *Schizosaccharomyces pombe*, which differ in their biochemistry but show similar dynamics. In *M. xanthus*, polarity sets the direction of motion. A cell moves toward its leading pole, where the GTPase MglA accumulates and activates the motility machinery. When the cell reverses, its polarity switches to the opposite pole^23^. Reversals have been proposed to be triggered by frustration of movement in the intended direction due to crowding (Fig. 1A and ref. 21). In *S. pombe*, polarity sites are growth sites. The active form of the GTPase Cdc42 either concentrates at one cell pole or oscillates between the two poles (Fig. 1B and ref. 14). Our time-lapse microscopy of *S. pombe* further suggests that monopolar cells, oscillating cells, and cells with irregular dynamics coexist within the same population (Figs. 1C and S1).

**Figure 1.**
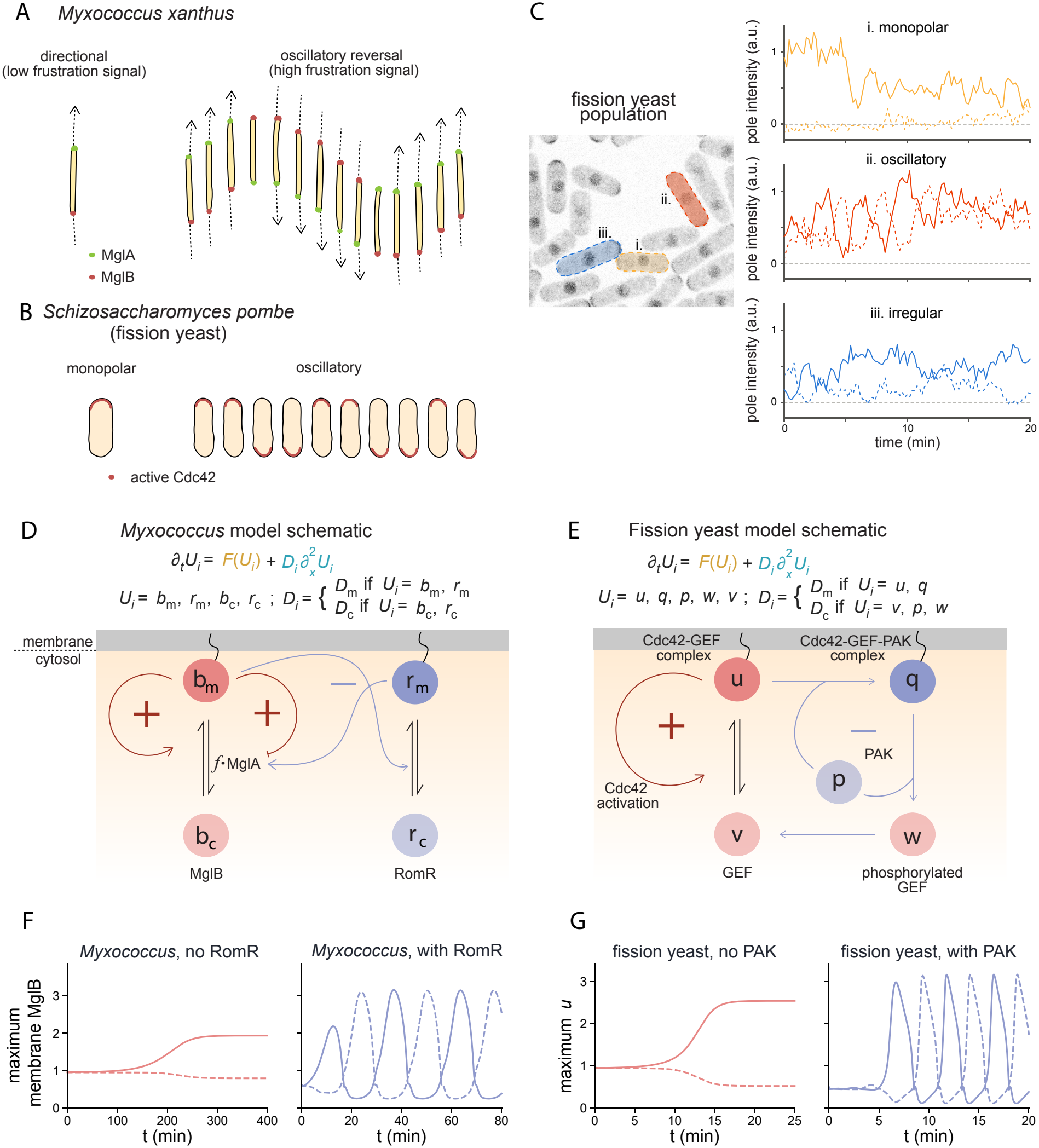
Cell polarity systems with unrelated molecular mechanisms share the essential features of mass-conserving reaction-diffusion systems. (**A**), (**B**) Polarity dynamics of *M. xanthus* (A) and of the fission yeast *S. pombe* (B). Both show either a monopolar or an oscillatory mode in experiments. *M. xanthus* uses the Frz chemosensory system to regulate its reversals, the changes in its direction of movement. A cell keeps its direction when it is not frustrated and reverses when frustrated^21^. *S. pombe* uses the Cdc42 polarity module to regulate growth at its poles^9^. (**C**) *S. pombe* cells encoding the active Cdc42 probe CRIB-3*×*GFP^22^ in one microscopy field, and three representative cells showing different dynamics: monopolar, oscillation between poles, and irregular dynamics. (**D**) The schematic of the *M. xanthus* model, derived from the model of Guzzo et al. but variables reduced to the membrane and cytosolic MglB (*b*_m_, *b*_c_) and RomR (*r*_m_, *r*_c_). MglA is not a variable and enters through an activity that membrane RomR brings and membrane MglB inhibits. The variable *f* represents the signal intensity that scales the removal of MglB by MglA at the pole (Methods). (**E**) The schematic of the *S. pombe* model. The five variables include the membrane complexes Cdc42-GEF (*u*) and Cdc42-GEF-PAK (*q*), cytosolic GEF (*v*), its phosphorylated form (*w*) and cytosolic PAK (*p*). Black arrows: exchange between the membrane and the cytosol. Colored arrows: the reactions of the positive feedback (red), which polarizes the cell, and of the negative feedback (blue). (**F**), (**G**) Simulations of the reaction-diffusion models with and without the negative regulators RomR and PAK. Frustration signal *×*1 in (F). See detailed model equations and parameters in Methods.

Each system is described by an MCRD model. For *M. xanthus*, we adapted the reaction network from Guzzo et al.^23^, which tracks the interactions and membrane binding of proteins MglA, MglB, and RomR (Fig. 1D). In this model, MglB recruits itself cooperatively, and MglA and MglB inhibit each other, which together form two positive feedbacks on MglB. MglB also recruits RomR, which in turn recruits MglA that removes MglB, closing a negative feedback loop. The frustration signal scales the rate at which MglA removes MglB by a factor ‘*f*’ (Methods). To reduce the system, we assume that MglA and MglB quickly equilibrate, such that MglA concentrations can be approximated as a function of MglB concentrations, leaving only four variables (the membrane and cytosolic forms of MglB and RomR) to represent the system (Fig. 1D). To model the rod-shaped cell, we consider the reaction-diffusion PDE on a 1D spatial domain with reflective boundary conditions. The cytosolic and the membrane-bound forms can freely diffuse across the domain with a fast or a slow diffusion constant, respectively.

For *S. pombe*, we developed a model of the cell polarity machinery. Active Cdc42 recruits the scaffold Scd2 and the Cdc42 GEF Scd1 (v) from the cytosol to form a membrane-bound complex (u)^24,25^. Since the GEF activates Cdc42, this recruitment generates a positive feedback loop which locally enriches membrane concentrations of Cdc42, GEF, and other polarity proteins. Here, we centered the model around the GEF (Fig. 1E), because it is the limiting protein that dominates polarity dynamics^10^. In addition, the PAK kinase Pak1 (p) is recruited from the cytosol by the membrane complex (u), forming a second membrane complex (q). PAK phosphorylates the complex to induce depolarization by complex dissociation, possibly via endocytosis^19^. The dissociated GEF (w) is then dephosphorylated and restored as the cytosolic GEF (v). In summary, this model describes how GEF cycles through four states (v, u, q, w) while PAK cycles through two states (p, q), such that the quantities v+u+q+w and p+q are each conserved. This cycle resembles that of the Min system of *E. coli*^2^ except the positive feedback is assumed nonlinear^26,27^. Like for *M. xanthus*, the model is solved on a 1D domain with reflective boundary conditions, where cytosolic forms diffuse fast and membrane-bound forms slowly.

The two models are biochemically distinct but utilize similar principles. In both models, one mass-conserved protein, MglB or GEF, recruits itself to the membrane through nonlinear positive feedback. Alone, such a mass-conserving activator-substrate system is sufficient to generate stationary monopolar modes by Turing instability (Fig. 1F, G, red and ref. 28). A second mass-conserved protein, RomR or PAK, introduces negative feedback, which allows pole-to-pole oscillatory dynamics in addition to the original stationary pattern (Fig. 1F, G, blue). The two models thus exhibit similar monopolar or oscillatory dynamics. Numerical simulations of the PDE model predict these dynamics well from a given initial condition. They do not explain, however, which end states are possible, and how the transitions occur between states or as parameters change. This requires a more analytical approach.

### 2.2 Construction of a phase plane from the *Myxococcus xanthus* model

To understand these polarity-driving PDE models more systematically, our goal is to visualize them on phase planes, where system dynamics are represented by how a given non-equilibrium state evolves into another. To find the non-equilibrium states, we observe a snapshot of the *M. xanthus* model simulation (Fig. 2A). The distribution of RomR and MglB in the left half of the cell is almost flat, resembling a homogeneous steady state, while that of the other half resembles a monopolar steady state, even though the whole cell has not reached equilibrium as a full profile. This suggests that the local shape of each half reaches a fast equilibrium such that reactions (Fig. 2B, gold arrows of each bin) and diffusion (Fig. 2B, the differences of teal arrows through the left and the right border of a bin) are balanced locally, whereas long-range diffusion between the two halves (Fig. 2B, the teal arrow J in the middle) is slow. Assuming steady states within each half, we consider the construction of a non-equilibrium quasi-steady state as a pair of boundary value problems (Fig. 2B). We assume no flux (reflective) boundary conditions at the two cell ends, and a shared diffusive flux between the two halves at the middle. The flux results in a small uniform addition/reduction of mass *s* to either half-cell and drives PDE dynamics.

**Figure 2.**
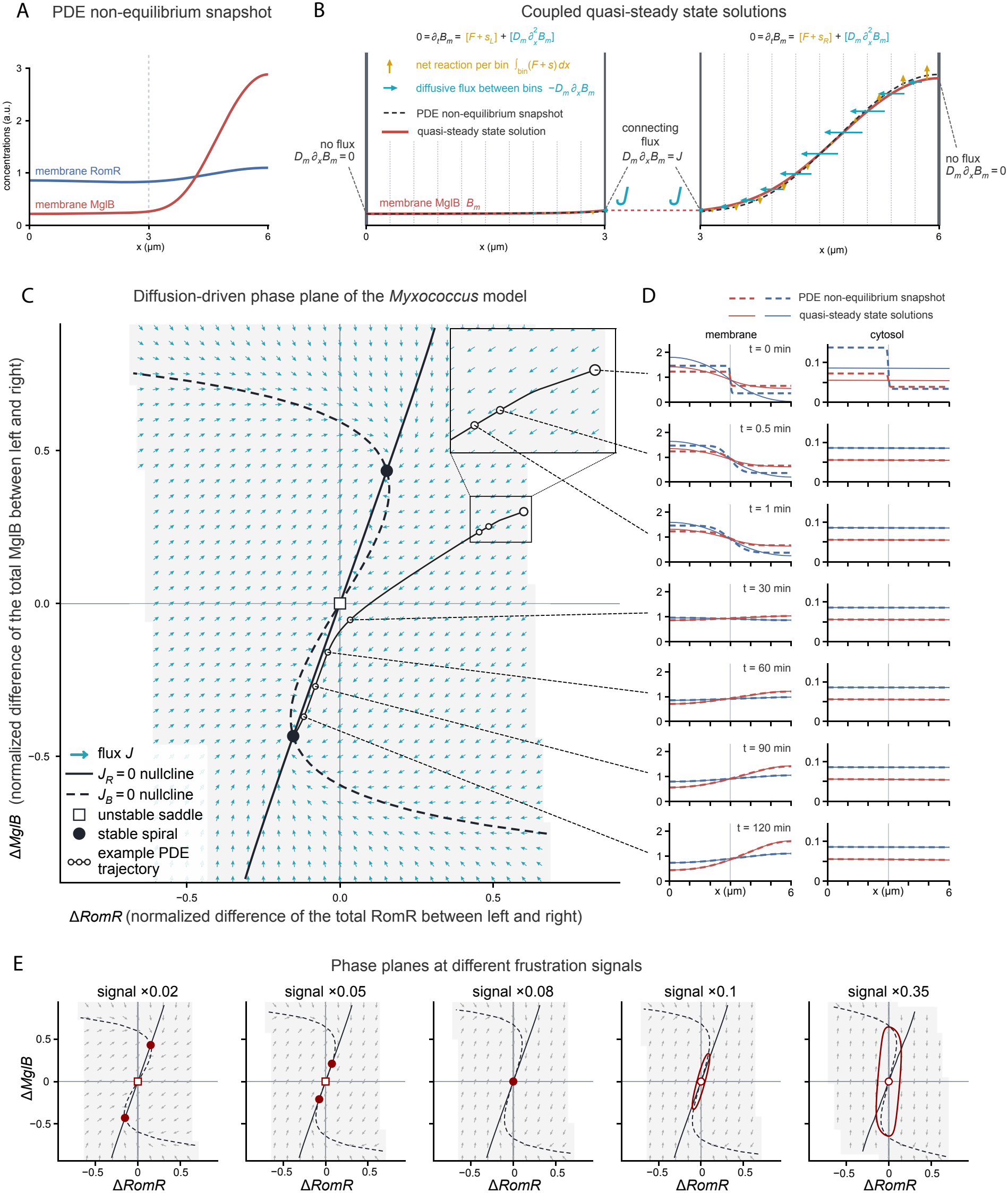
A phase plane built from diffusion between the two halves of the cell describes the dynamics of the *Myxococcus xanthus* model. (**A**) Membrane profiles of RomR (blue) and MglB (red) in a simulation of the PDE model at frustration signal *×*0.35. (**B**) The coupled quasi-steady state computed at a given protein mass imbalance between each half. The two halves are solved for their steady states as a pair of boundary value problems, with no-flux at the poles and continuous concentrations and fluxes at the middle (Methods). Solid red line: membrane MglB in the quasi-steady state solution. Dashed black line: the PDE-model non-equilibrium snapshot. Amber arrows: the net reaction integrated over each spatial bin. Cyan arrows: diffusive flux between bins, including the shared flux at the interface between the two halves. The shifts s_L_ and s_R_ are homogeneous source terms. (**C**) The phase plane at frustration signal *×*0.02. The coordinates Δ*RomR* and Δ*MglB* are the amounts in the left half minus those in the right half, including both membrane and cytosolic proteins. Grey area: points where quasi-steady states exist. Cyan arrows: the directions of the diffusional flux through the middle. The RomR nullcline (solid) and MglB nullcline (dashed) cross at two stable spirals (filled circles) and an unstable saddle (open square). Black line: a simulation of the PDE model started with each half uniform (grey dot), which approaches one of the stable fixed points. Open circles: the times shown in (D). Inset: the first minute, magnified. (**D**) Profiles at the times marked in (C), on the membrane (left) and in the cytosol (right). RomR is blue, and MglB is red. Solid lines: quasi-steady states computed at the same half-cell protein amounts as the simulation. Dashed lines: the PDE-model non-equilibrium snapshots. (**E**) Phase planes as the frustration signal increases. At *×*0.02 and *×*0.05, two stable fixed points (filled red circles) and a saddle (open red square) exist. At *×*0.08, the central fixed point is stable. At *×*0.1 and *×*0.35, it is unstable (open red circle), and the PDE-model simulation follows a closed loop (red), showing repeated reversals.

With the non-equilibrium states constructed, we can now plot the phase plane. The two axes are the mass differences between the two halves, Δ*RomR* and Δ*MglB*, as in Brauns et al.^20^. Every grid point on the mass-imbalance coordinate (Δ*RomR*, Δ*MglB*) specifies conditions for the boundary value problems as described above, such that we can solve for the respective fluxes of RomR and MglB at the middle of the cell, and construct a phase plane from the resulting flux vectors (Fig. 2C). The plane then visualizes how Δ*RomR* and Δ*MglB* will evolve from any state, so the classic tools of phase-plane analysis can apply. In the example of Fig. 2C, we plot each nullcline as the line where the flux of one protein, RomR (bold black line) or MglB (dashed line), is zero through the middle of the cell. The two nullclines cross at three fixed points, which are steady states of the PDE system, found from the phase plane. The two stable fixed points (black dots) are point-symmetric with respect to the unstable saddle (white square), which sits at the center of the plane, where the two halves hold the same amounts. The arrows thus carry the cell to one of the two stable fixed points, a monopolar steady state where MglB and RomR gather at the same pole.

To test the phase plane, we run a simulation of the PDE model independently of the phase plane and follow Δ*RomR* and Δ*MglB* along it (Fig. 2C, empty circles connected by a black line). We start the simulated cell from a step function reflecting two uncoupled well-mixed half-cells^20^, which is distinct from our coupled quasi-steady-state solution. The MglB/RomR profiles quickly relax to the quasi-steady-state solutions in the first few minutes (Fig. 2C inset, Fig. 2D). The simulation then follows the arrows accurately and ends on one of the stable fixed points predicted by the phase plane (Figs. 2D and S2A, B). Along the way, the simulated profiles nearly overlap with the quasi-steady states computed at the same points of the plane (Fig. 2D, dashed and solid lines), and the flux of each protein through the middle of the cell matches the arrows (Fig. S2B). This validates the quasi-steady state assumption and thus the phase plane. The phase plane therefore accurately predicts not only which steady state the simulation reaches but also the non-equilibrium trajectory it takes to get there.

The phase plane also shows how this dynamic changes when the cell receives a frustration signal (Fig. 2E). We vary the parameter *f* according to the original model^23^ (Fig. 1D and Methods). At low signal, the plane keeps its two stable fixed points, and the cell stays polarized in one direction (signals ×0.02 and ×0.05). As the signal rises, the two stable fixed points move towards the center and merge with the saddle in a supercritical pitchfork bifurcation into a single stable fixed point (×0.08). The stable state is now homogeneous, with the same amounts in both halves. At a higher signal, this point turns unstable (open red circle) in a supercritical Hopf bifurcation, and the system spirals out into a limit cycle (closed loop, red), which recapitulates polarity reversals (signals ×0.1 and ×0.35). The loop grows with the signal and recovers the relaxation oscillator of Guzzo et al.^23^, from which our model is derived.

### 2.3 A phase atlas of multiple sheets reveals the governing structure of fission yeast polarity dynamics

We next apply the diffusion-driven phase plane analysis to the fission yeast polarity model, generating an atlas of multiple phase planes. Here, several different quasi-steady-state solutions can often exist at the same point of the plane. We classify solution types by the shape of Cdc42-GEF complex (u) distributions (Fig. 3A, insets). A half-cell can be flat without a peak, can contain half a peak at its pole, or a full peak. Combining the shapes of the two halves gives the full quasi-steady state profiles and the identities of each phase plane. In this parameter set, five sheets of phase planes constitute the full phase atlas (Fig. 3A): *no-peak/no-peak* (teal), *no-peak/half-peak* (orange), *half-peak/no-peak* (blue), *no-peak/full-peak* (pink), *and full-peak/no-peak* (purple). These sheets overlap in some regions of the plane, where a point then carries several solutions. How are these overlapping sheets related to each other, and why do multiple solutions coexist?

**Figure 3.**
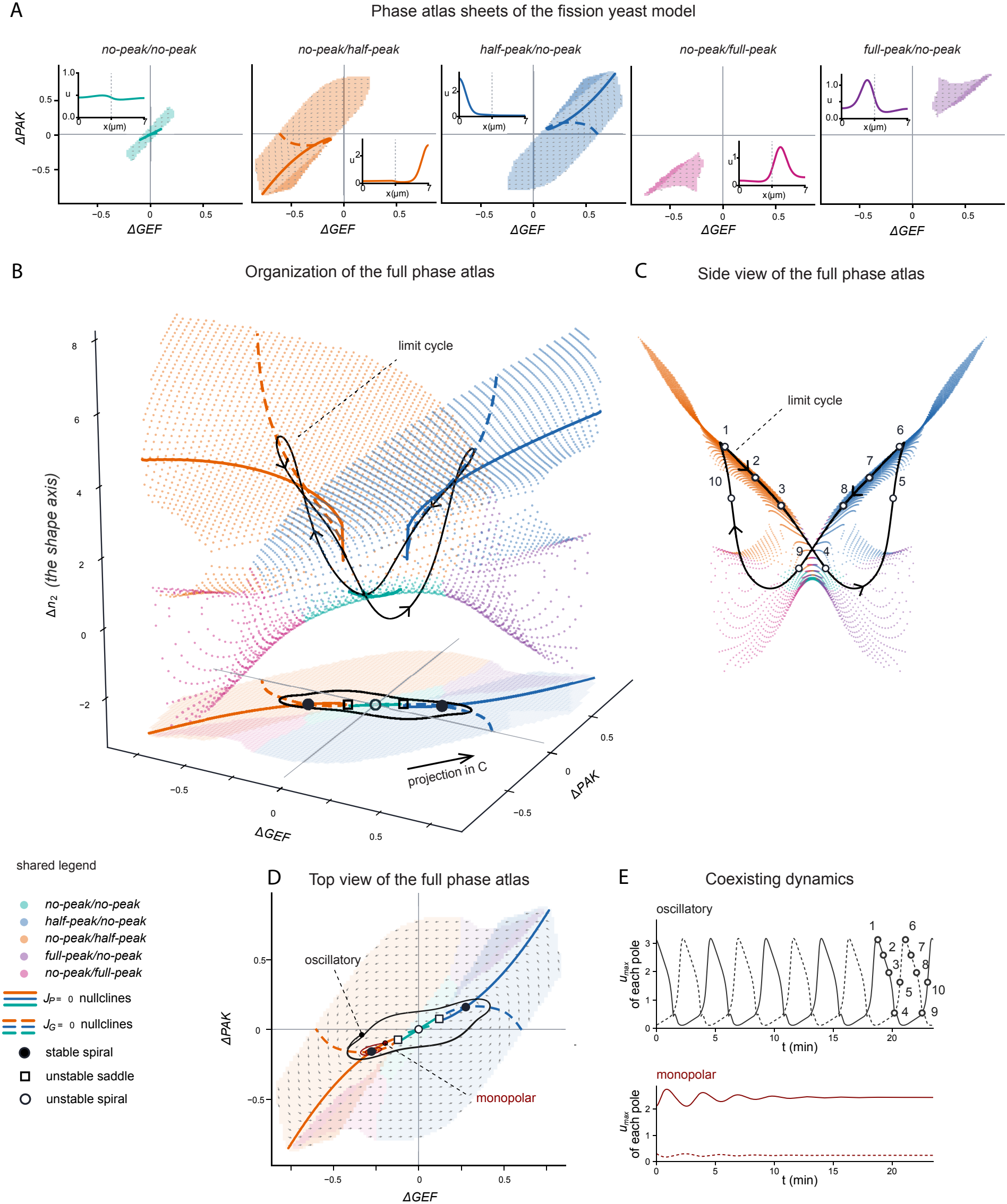
The folded phase atlas organizes coexisting monopolar and oscillatory dynamics in the fission yeast model. (**A**) Five sheets of the phase atlas for a 7 µm cell. Each sheet is named by the profile of the active Cdc42-GEF complex *u* in the left half, then the right half: no-peak, flat without a peak; half-peak, with half a peak at the pole; full-peak, with a full peak in the interior of the half. Colored areas: the regions covered by each sheet. Insets: representative *u* profiles. The coordinates Δ*GEF* and Δ*PAK* are the protein mass imbalances between the two halves. Arrows: the directions of the diffusional flux. Solid lines: *J* _P_ = 0 nullclines. Dashed lines: *J* _G_ = 0 nullclines. Each is drawn in its sheet color. (**B**) The atlas in three dimensions. The shape axis Δn_2_ separates quasi-steady profiles with the same mass imbalances by the pole-to-center imbalance of *u* (Methods). Black line: the limit cycle of a PDE-model simulation, with its projection on the plane below (Movie S1). (**C**) Side view along the arrow in (B). The limit cycle follows the *no-peak/half-peak* sheet (points 1–3), leaves it and reaches the *half-peak/no-peak* sheet (points 4, 5), follows that sheet (points 6–8), and returns to the first sheet (points 9, 10). During each transition, the trajectory temporarily leaves the quasi-steady sheets (Movie S1). (**D**) Top view of the atlas. The nullclines cross at five fixed points: two stable spirals (filled circles), two saddles (open squares), and an unstable spiral at the center (open circle). Two PDE-model simulations with the same parameters approach either the limit cycle (black, oscillatory) or a monopolar fixed point (dark red). (**E**) Maximum *u* in the right half (solid) and left half (dashed) for the simulations in (D), oscillatory (top) and monopolar (bottom). Points 1–10 mark the same times as in (C).

To better visualize how the overlapping sheets are arranged, we add a third axis that separates the solutions by their shape. We define this third axis as 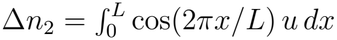. The weight cos(2*πx/L*) is +1 at both poles of the cell and -1 at the middle of the cell, so Δ*n*_2_ is not a free variable, but rather a “shape axis” that visualizes the pole-to-center imbalance of u: monopolar solutions have Δ*n*_2_ *>* 0, a homogeneous solution Δ*n*_2_ ≈ 0, and a peak close to mid-cell Δ*n*_2_ *<* 0. In three dimensions, what looks like an overlap on the plane is a fold, which stacks several solutions above the same point (ΔGEF, ΔPAK) (Figs. 3B, C and S3). The half-peak sheets (orange and blue) rise on either side of the no-peak sheet (teal), while the full-peak sheets (pink and purple) lie lower. The *M. xanthus* phase planes progressively fold in a similar way as the frustration signal increases (Fig. S2C). Each point of the atlas thus stands for a single quasi-steady state, with its own protein profile, so a simulation of the PDE model can be placed on it and read as a sequence of profiles.

Read in this way, the oscillation of the PDE model is an alternation between two monopolar profiles (Fig. 3B, C). The cell first carries a peak at its right pole, and its limit cycle stays close to the *no-peak/half-peak* sheet. It drifts along this sheet, following the predicted trajectory until it reaches the cliff where the sheet ends and falls off. For a short time, its profile matches no quasi-steady state and lies outside every sheet. It then quickly lands on the *half-peak/no-peak* sheet, with the peak now at the left pole, and the same path, mirrored, brings it back to the *no-peak/half-peak* sheet (points 1 to 10, Fig. 3C, E, Movie S1). The PDE oscillation dynamics is thus a novel form of relaxation oscillator that shuttles between two alternating phase atlas sheets.

We can calculate the nullclines according to the vector fields of each phase atlas sheet. Combining all sheets connects the nullclines and reveals five steady states: An unstable spiral on the *no-peak/no-peak* sheet that reflects the homogeneous steady state, two saddles at the boundaries between the *no-peak/no-peak* sheet and the *half-peak/no-peak* or the *no-peak/half-peak* sheet, and two stable spirals on the *half-peak/no-peak* and the *no-peak/half-peak* sheets (Fig. 3B, D). Steady states computed directly from the PDE sit at these five fixed points, with the same stability (Fig. S4A), which confirms the unique prediction from the phase atlas (Fig. S4). The stable spirals show that two mirroring monopolar states coexist with the oscillatory state as possible end states, without any parameter change. PDE simulation confirmed this coexistence (Fig. 3D, E).

### 2.4 The phase atlas captures polarity mode transitions experimentally observed in a fission yeast population

The phase atlas reveals that the fission yeast deterministic model can end in either the oscillatory or the monopolar states separated by a boundary, provoking the question of whether a stochastic model can hop between the two. To recapitulate these complex dynamics, we introduced a noise term acting on membrane-bound species in the model. The stochastic simulations show erratic oscillations. From the top view of the phase atlas, it reveals that the polarity system is trapped by either the limit cycle for oscillation or two basins around the monopolar fixed points (Fig. 4A, phase plane). The system can remain in the monopolar mode with fluctuations or in sustained oscillation (Fig. 4B, yellow and red curves). Additionally, stochasticity allows the system to hop between two types of polarity dynamics (Fig. 4B, blue curve). Notably, some trajectories fail to switch polarity to the opposite end during oscillation, resulting in a skipped cycle or a temporarily altered period (Fig. 4B, red and blue curves). Thus, the model within one parameter set is able to recapitulate not only the coexistence of monopolar and oscillatory dynamics at the population level but also the random transitions between these two modes observed in experiments (Figs. 1C and S1). The model therefore also predicts that fission yeast cells would often transition reversibly between the monopolar and the oscillatory states in prolonged time-lapse imaging (Fig. 4C). This should hold even if we keep the cell length L fixed, suggesting a mechanism of polarity transition distinct from the current understanding, that fission yeast polarity modes switch with cell length^9,14^.

**Figure 4.**
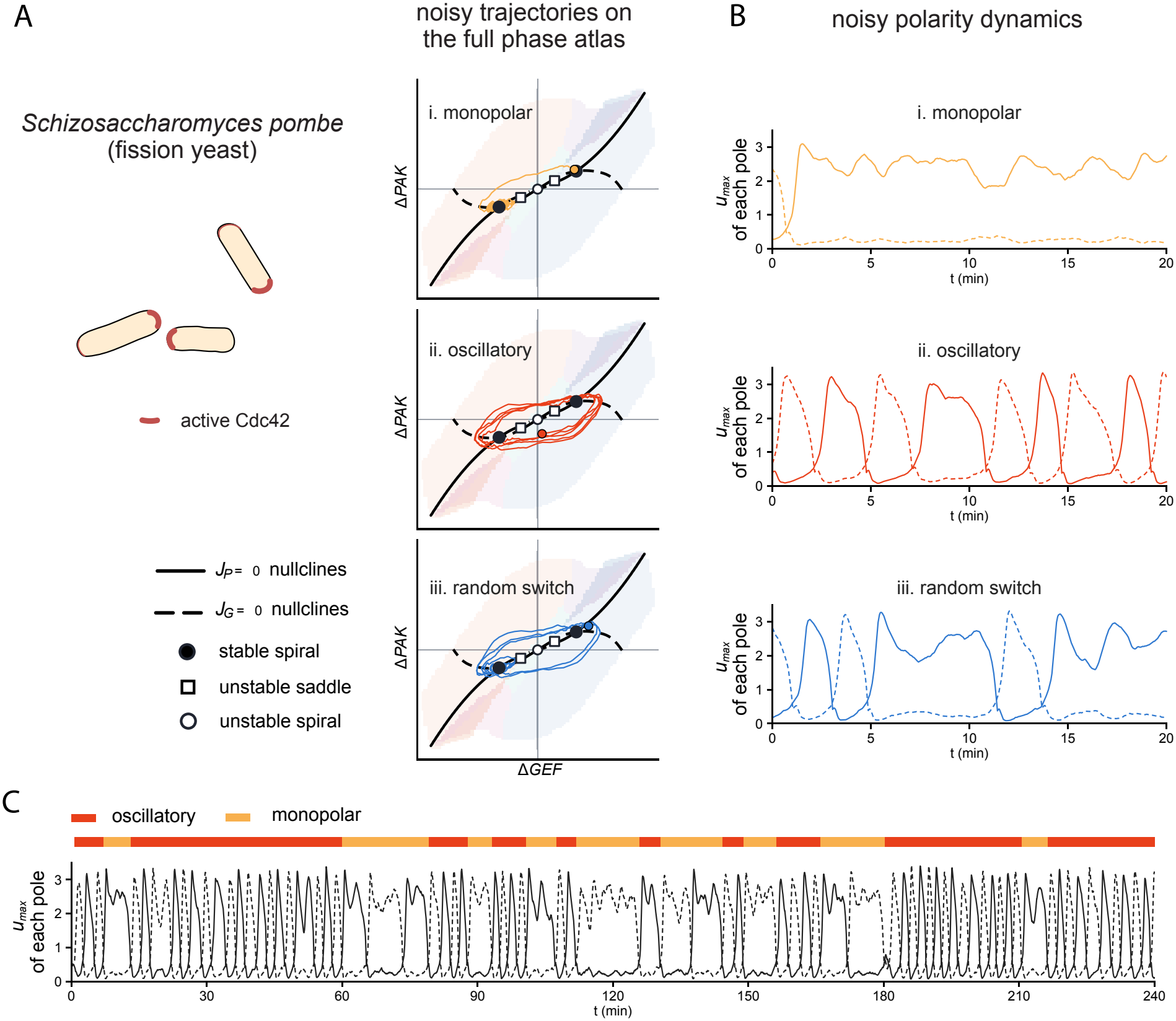
Noise drives transitions between coexisting monopolar and oscillatory dynamics. (**A**) Schematic of *S. pombe* corresponding to Fig. 1C and three noisy simulations on the phase atlas (right), with the same parameters as in Fig. 3. Solid black lines: *J* _P_ = 0 nullclines. Dashed black lines: *J* _G_ = 0 nullclines. Filled circles: stable spirals. Open squares: saddles. Open circle: the unstable central spiral. The trajectories remain around a monopolar fixed point (yellow, top), follow the oscillatory cycle (red, middle), or switch between the two types of dynamics (blue, bottom). (**B**) Maximum *u* in the right half (solid) and left half (dashed) for the simulations in (A), in the same order and colors. The monopolar state fluctuates, the oscillations have irregular periods, and the switching trajectory alternates between oscillatory and monopolar intervals. Each row shows a 20-minute excerpt of one run, with time reset to zero at the start. Noise acts on the membrane species *u* and *q* while conserving both protein totals (Methods). (**C**) One noisy simulation over 240 minutes. Bar: oscillatory (red) and monopolar (yellow) intervals. An interval is monopolar when the same pole stays high for more than 5 minutes.

### 2.5 Transitions between higher polarity modes resemble branching fungal hyphae

Higher polarity modes can exist in cell polarity systems. For instance, in *A. gossypii*, a filamentous Ascomycete fungi that shares a conserved polarity machinery with the fission yeast^29^, growing hyphae can branch both apically, when a polarity site splits into two, and laterally, where a new polarity site forms at the distal pole in coexistence with the original ones^30^ (Fig. 5A). We explored how the phase atlas can elucidate multipolarity using our fission yeast model as a proof of concept. In a longer cell, the *full-peak/no-peak* and the *full-peak/half-peak* sheets also exist in the phase atlas (Fig. 5B). Following the vector field, the PDE model can evolve from the *half-peak/no-peak* sheet, and transition into the *full-peak/no-peak* sheet (Fig. 5C) as the original peak splits (Fig. 5D). The trajectory then leaves the *full-peak/no-peak* sheet and hops onto the *full-peak/half-peak* sheet as a new polarity site emerges from the opposite pole. The trajectory eventually converges and remains a *full-peak/half-peak* state for a long time, resembling the schematic in Fig. 5A. Additional trajectories on the same phase atlas demonstrate apical branching without the following side branching, or coexisting apical pole and the side pole without going through apical branching (Fig. S5). This demonstrates that the phase atlas is applicable to polarity dynamics that involve multiple polarity sites, even polarity sites localized away from the two poles.

**Figure 5.**
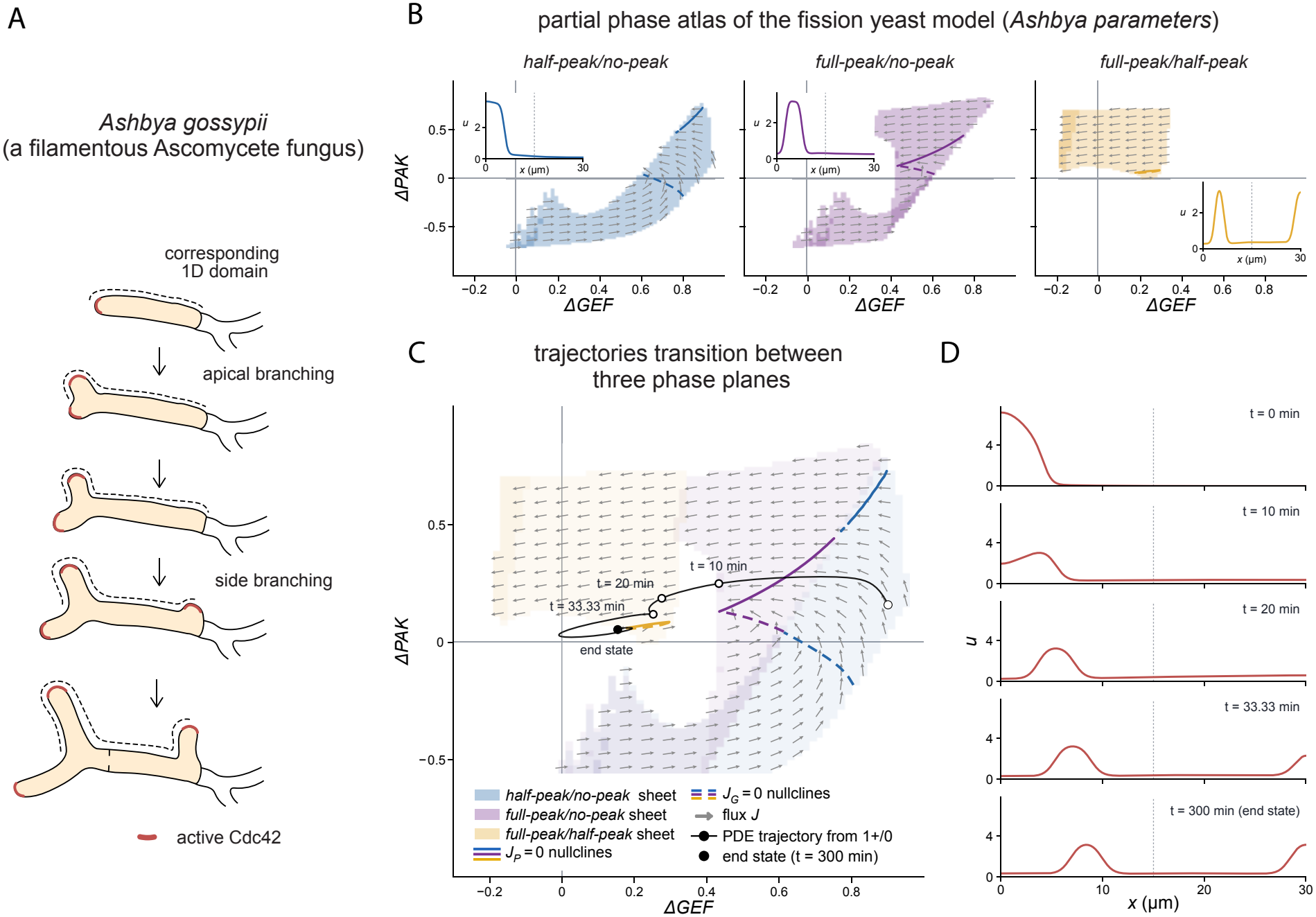
The phase atlas describes transitions between higher polarity modes in a longer cell. (**A**) Schematic representation of apical and side branching in *Ashbya gossypii*, summarized from ref. 30. Red: active Cdc42. Dashed path: the corresponding 1D domain. (**B**) A partial phase atlas of the fission yeast model with the *A. gossypii* parameter set, used here as a conceptual model of fungal polarity. Cell length: 30 µm, total PAK mean concentration one-third of the fission yeast parameter (Methods). The three sheets are *half-peak/no-peak* (blue), *full-peak/no-peak* (purple), and *full-peak/half-peak* (gold). Coordinates and shapes are defined as in Fig. 3. Colored areas: the regions covered by each sheet. Insets: representative *u* profiles. Solid and dashed lines: *J* _P_ = 0 and *J* _G_ = 0 nullclines, respectively, in the sheet color. (**C**) A PDE-model trajectory (black) passes from the *half-peak/no-peak* sheet to the *full-peak/no-peak* sheet, then to the *full-peak/half-peak* sheet. Open circles: *t* = 10, 20 and 33.33 minutes. Filled circles: the start and the end state at *t* = 300 minutes. (**D**) Profiles of *u* at *t* = 0, 10, 20, 33.33 and 300 minutes, from top to bottom. The half-peak at the left pole becomes a full peak in the interior, and a second peak appears at the right pole. The end state has the *full-peak/half-peak* shape.

## 3 Discussion

Since the era of Henri Poincaré, the key insight of dynamic systems theory is that we can analytically understand the dynamics of complex systems by analyzing the steady states and quasi-steady states geometrically^31^. Inspired by that, we treat each pair of steady-state spatial patterns of two coupled half domains as a quasi-steady state, and collectively call them the phase atlas, around which the PDE dynamics evolve. The key innovations of this approach are the successful construction of the quasi-steady state solutions, the implementation of phase plane analyses, and the reduction of the spatial coordinate without losing spatial features.

The construction of the phase atlas was possible owing to key constraints relevant to the biology of cell polarity systems. In yeasts, FRAP experiments demonstrate that the timescale of polarity protein exchange is around 2–4 seconds^19,32,33^, while the timescale for full resolution of a polarity site happens in minutes^14,32^. Similar arguments can be made for *M. xanthus* polarity^23^, and the *C. elegans* PAR system^34^. This supports treating each half as a quasi-steady state approximation where local spatial patterns relax toward a quasi-steady state profile at a faster timescale than mass-redistribution^35^. This allowed us to construct the coupled quasi-steady state solutions and the phase atlas (Fig. 2B). Taken together, the phase atlas is not restricted to the example models we show, but can likely apply to updated polarity models of *M. xanthus*^36^, as well as a broad range of cell polarity systems.

The phase atlas revealed the underlying structure of polarity transitioning between different modes in three conceptual layers. Firstly, cell polarity can undergo a non-equilibrium transition between different polarity modes within a trajectory. The fission yeast phase atlas demonstrated how dynamics on a limit cycle hop between two phase planes (Fig. 3C). On the phase planes, the system evolves close to equilibrium and is slow, while in between the phase planes, the system is far from equilibrium and evolves fast. The transition between phase planes thus manifests itself as a novel relaxation oscillator. Secondly, cell polarity can transition between different end states with noise. In the fission yeast phase atlas, we show that the monopolar mode and the oscillation are coexisting end states separated by a boundary. Noise can drive a system across that boundary and result in random transitions between monopolar and pole-to-pole oscillation (Fig. 4A), providing a novel understanding of the experimental observations (Fig. 1C). Thirdly, cell polarity can transition with a change of a parameter due to environmental cues or a change in the cell state. The *M. xanthus* phase atlas rationalized how different levels of frustration signal change cell behavior through how nullclines change their shapes and the corresponding bifurcation (Fig. 2E). By analyzing the phase atlas, we do not just observe the complex transitions of PDE systems in multiple simulations, but begin to understand them geometrically at a systems level.

The phase atlas retains key spatial features of the PDE, represented by a finite collection of phase planes. Traditional ODE approaches rely on assumptions about the possible existence and location of polarity sites, and are thus confined to the morphological properties of a single targeted system. By retaining the spatial features, the phase atlas analysis allows us to generalize the polarity properties of the same model from the fission yeast, where polarity sites stay at either pole of the cell, to filamentous fungi, where they can also form in the middle of a cell. Built directly from PDE systems, the phase atlas is a unifying theoretical framework across cells of different morphologies that more naturally reflects how nature evolves the same molecular machinery in various species and cell types to exhibit drastically different cell polarity features.

## 3.1 Limitations of the study

The 2D phase plane can only depict polarity systems with two mass-conserved proteins, but allows that these proteins may each transition between different states. In cases where there are more than two, such as the MglA-MglB-RomR polarity module of *M. xanthus*, we show that model reduction to only MglB and RomR is possible. Bifurcation can be obvious on a simple phase atlas (Fig. 2E), but become less apparent in cases where phase planes overlap in complicated atlas (Figs. 3 and 5). In Fig. 5, matching the fission yeast model to filamentous fungi is a conceptual proof of principle, as the morphology of the cell no longer fits the 1D modeling domain once branching happens. Future studies can further generalize the phase atlas with periodic boundary conditions for cells with more complex morphology, or to systems with a growing domain.

## 4 Methods

### 4.1 Strains and culture

*S. pombe* strains expressing CRIB-3×GFP were used for fluorescence microscopy. The CRIB-3×GFP strain was based on the Cdc42-GTP biosensor described previously^22^. Cells were routinely cultured in Edinburgh minimal medium 2 (EMM2)^37^ with shaking at 25 °C. Before physiological analysis, cells were maintained in exponential growth phase for at least eight generations.

### 4.2 Live-cell microscopy

For live-cell imaging, cells were immobilized on a 1% EMM agarose pad and maintained at 25 °C in an imaging chamber. Time-lapse fluorescence imaging was performed using a high-speed confocal microscope (40 µm pinhole, Dragonfly, Andor) equipped with a 63× water-immersion objective (NA 1.2). GFP fluorescence was excited at 488 nm, and detected at 525 nm with 450-millisecond exposures, and images were acquired at 12-second intervals over a total period of 20 minutes to monitor the spatiotemporal dynamics of CRIB-3×GFP fluorescence in living cells.

### 4.3 Models

We study two polarity models in two organisms: the Gram-negative bacterium *M. xanthus* and the fission yeast *S. pombe*. Both are mass-conserving reaction-diffusion models solved on a 1D cell, *x* ∈ [0, *L*], with no-flux at the two poles.

#### The *Myxococcus xanthus* model

The *M. xanthus* model is derived from the three-protein relaxation oscillator of Guzzo et al.^23^, which follows MglA, MglB and RomR at the two poles of the cell. In the model, MglB recruits itself cooperatively to the poles. This positive feedback gathers MglB at one pole and recruits RomR. RomR then recruits MglA, and MglA removes MglB from that pole, which pushes MglB to the opposite pole and reverses the polarity.

We write this model in space: each protein has a membrane variable and a cytosolic variable, *a*_*m*_ and *a*_*c*_ for MglA, *r*_*m*_ and *r*_*c*_ for RomR, *b*_*m*_ and *b*_*c*_ for MglB,

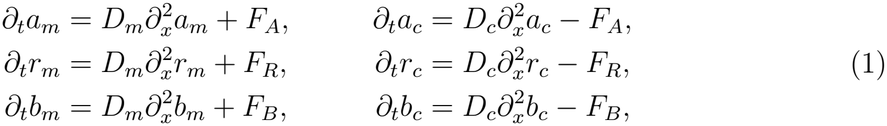

with *F*_*A*_, *F*_*R*_ and *F*_*B*_ the reaction terms,

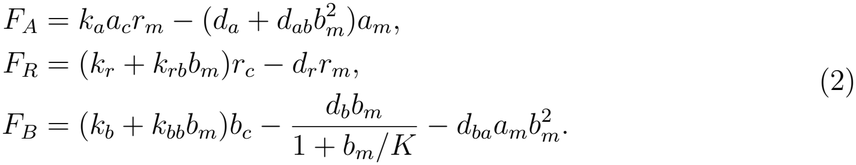

The phase plane has one axis per conserved quantity, and the three-protein model conserves three: MglA, RomR and MglB. MglA is therefore taken at its local quasi-steady state, *F*_*A*_ = 0, neglecting its membrane diffusion and taking cytosolic MglA, which diffuses fast, as uniform and constant. This gives 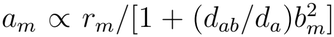: membrane MglA increases with membrane RomR and decreases with membrane MglB. We keep this form as the effective activity

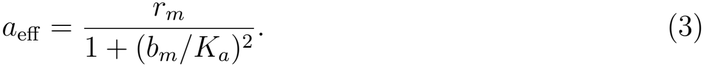

Its prefactor is absorbed into *d*_*ba*_, and *K*_*a*_ is fitted with the other rates. The effective activity replaces *a*_*m*_ in *F*_*B*_, which becomes

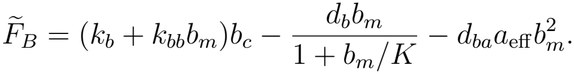

The two MglA variables are eliminated, and the model conserves two quantities, RomR and MglB.

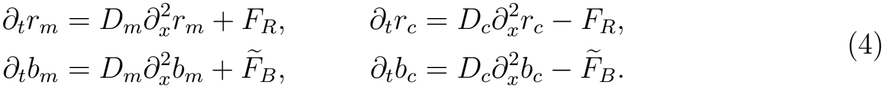

After the reduction, the rate constants were refitted so that the model could exhibit oscillations from pole to pole. Table 1 gives the values used, for which this oscillation is a relaxation oscillation, as in Guzzo et al.^23^. The conserved quantities are 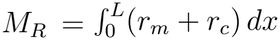 and 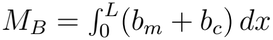. Concentrations are given in units of the mean total densities *M*_*R*_*/L* and *M*_*B*_*/L*.

**Table 1.** Parameters of the *Myxococcus xanthus* model. Rates in min^−1^, concentrations in units of the mean total density of each protein.

| symbol | meaning | value |
|---|---|---|
| *k<sub>r</sub>* | basal RomR attachment | 0.01 |
| *k<sub>rb</sub>* | RomR attachment promoted by membrane MglB | 0.36 |
| *d<sub>r</sub>* | RomR detachment | 0.033 |
| *k<sub>b</sub>* | basal MglB attachment | 8.1 |
| *k<sub>bb</sub>* | cooperative MglB self-recruitment | 3.5 |
| *d<sub>b</sub>* | MglB detachment | 5.4 |
| *K* | saturation constant of the inhibition of MglB detachment | 0.11 |
| *d<sub>ba</sub>* | MglB removal by *a*<sub>eff</sub> (fitted value, *f* = 1) | 210 |
| *K<sub>a</sub>* | inhibition constant of *a*<sub>eff</sub> by MglB | 0.15 |
| *D<sub>m</sub>* | membrane diffusion coefficient (µm<sup>2</sup> min<sup>−1</sup>) | 0.2 |
| *D<sub>c</sub>* | cytosolic diffusion coefficient (µm<sup>2</sup> min<sup>−1</sup>) | 120 |
| *L* | cell length (µm) | 6 |
| *M<sub>R</sub>* | total RomR | *L* |
| *M<sub>B</sub>* | total MglB | *L* |

We vary only the removal rate *d*_*ba*_ (the “signal”), scaling its baseline value listed in Table 1 by a factor *f* (“signal ×*f* “). Guzzo et al. proposed that the phosphorylated FrzX protein triggers the reversals. In their model, FrzX multiplies this same removal term, so that varying *d*_*ba*_ stands for varying the signal.

#### The *Schizosaccharomyces pombe* model

This model was built by analogy with the Min system of *E. coli*^2,38^ and adapted for the polarity of fission yeast. The variable *u* stands for active Cdc42 at the membrane, bound to its GEF Scd1 through the scaffold Scd2. Cytosolic GEF *v* binds the membrane at a basal rate and is recruited cooperatively by the membrane complex *u*, which in turn activates Cdc42, acting as the positive feedback^27^. The PAK kinase Pak1 carries the negative feedback. Cytosolic PAK *p* binds the membrane complex and phosphorylates it, which forms a second membrane complex, *q*. This complex disassembles into cytosolic Pak1 and phosphorylated GEF *w*, which must be dephosphorylated before it can bind the membrane again. Together, the two feedbacks give access to the oscillating mode. The membrane variables diffuse with *D*_*m*_ and the cytosolic variables with *D*_*c*_:

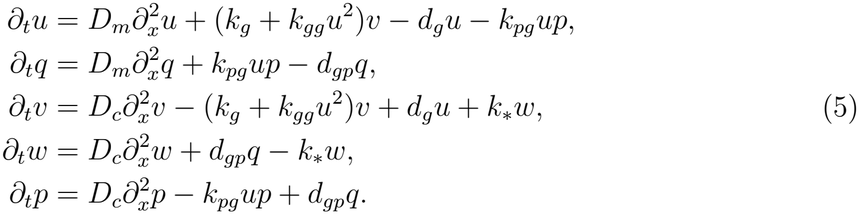

The model has five variables but conserves two quantities, GEF and PAK: 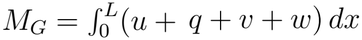 and 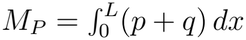. The complex *q* counts in both. Table 2 gives the parameter values.

**Table 2.** Parameters of the *Schizosaccharomyces pombe* model. Rates in s^−1^, concentrations are in units of the mean total GEF density.

| symbol | meaning | value | value (*A. gossypii*) |
|---|---|---|---|
| *k<sub>g</sub>* | basal attachment of cytosolic GEF | 1 | 1 |
| *k<sub>gg</sub>* | cooperative recruitment of GEF by the membrane complex | 0.59 | 0.59 |
| *d<sub>g</sub>* | detachment of the membrane complex | 0.19 | 0.19 |
| *k<sub>pg</sub>* | binding of Pak1 to the membrane complex | 76 | 76 |
| *d<sub>gp</sub>* | disassembly of the Pak1-bound complex | 0.55 | 0.55 |
| *k*<sub>\*</sub> | dephosphorylation of cytosolic GEF | 0.83 | 0.83 |
| *D<sub>m</sub>* | diffusion coefficient of *u*, *q* (µm<sup>2</sup> s<sup>−1</sup>) | 0.05 | 0.05 |
| *D<sub>c</sub>* | diffusion coefficient of *v*, *w*, *p* (µm<sup>2</sup> s<sup>−1</sup>) | 5 | 5 |
| *L* | cell length | 7 | 30 |
| *ρ* | ratio of total PAK to total GEF | 0.25 | 0.25/3 |
| *M<sub>G</sub>* | total GEF | 2*L* | 2*L* |
| *M<sub>P</sub>* | total PAK | 2*ρL* | 2*ρL* |

### 4.4 Phase-plane construction

The phase plane is built in the same way for the two models described above. Additional details and the full code are available at https://github.com/JChiouLab/PhaseAtlasAnalysis.

#### The two coordinates

Each model conserves two quantities, *M*_*R*_ and *M*_*B*_ for *M. xanthus* (RomR and MglB), *M*_*G*_ and *M*_*P*_ for *S. pombe* (GEF and PAK). The cell is cut into two halves at its middle, and the amounts of each conserved quantity in the left and right halves are

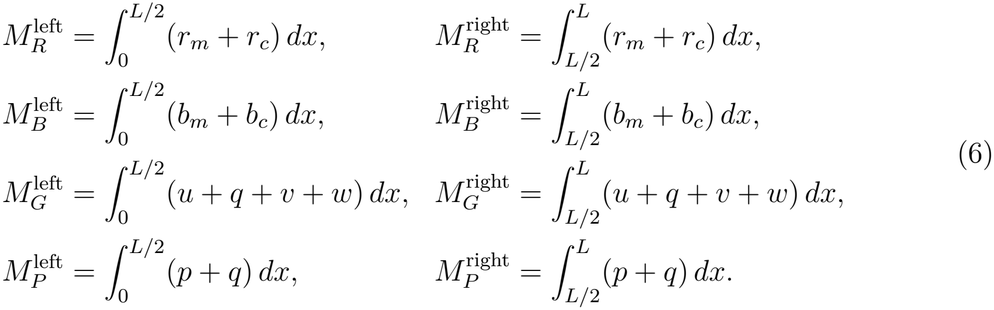

The two coordinates of the plane are the differences between the halves,

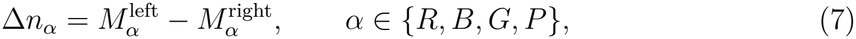

that is (Δ*n*_*R*_, Δ*n*_*B*_) for *M. xanthus* and (Δ*n*_*G*_, Δ*n*_*P*_ ) for *S. pombe*. Each point of the plane fixes the amounts in the two halves, 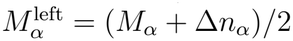 and 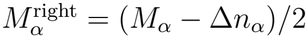. In the figures, (ΔRomR, ΔMglB), (ΔGEF, ΔPAK) is given as a fraction of the total of each mass-conserved protein Δ*n*_*α*_*/M*_*α*_.

#### Computing the quasi-steady states

At each point of the plane, the quasi-steady state of the two halves is the solution of a boundary value problem. The two halves are solved together, as one profile of the whole cell. Each half must hold the amounts set by the point of the plane, 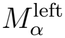 and 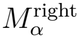. Because proteins still cross the middle, a half at fixed amounts is not exactly at steady state. We therefore add to each half one uniform source per conserved quantity, 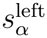 and 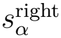, on a variable that holds only that quantity: *r*_*m*_ for RomR, *b*_*m*_ for MglB, *u* for GEF and *p* for PAK. These four sources are unknowns of the problem, like the profile. The profile and the sources solve

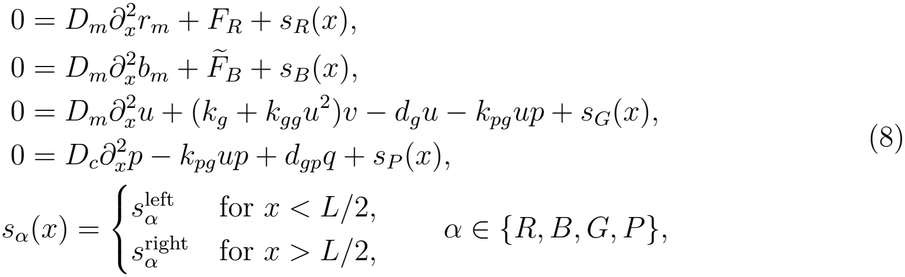

and every other variable of Eqs. (4) and (5) at steady state, no flux at *x* = 0 and *x* = *L*, every variable and its flux continuous at *x* = *L/*2, and the amounts of Eq. (6) imposed in each half. The continuity at the middle means that what leaves one half enters the other.

The problem is solved with MATLAB bvp4c^39^. A point of the plane can carry more than one quasi-steady state. Each half can be flat (*no-peak*), peaked at its pole (*half-peak*) or peaked in its middle (*full-peak*). The solver finds only one state at a time, and this state depends on the profile it starts from. We therefore prepare starting profiles of every shape, in two steps. First, we compute the three shapes for one half of the cell alone, over a range of amounts. The half solves Eq. (8) on 0 *< x < L/*2, with no-flux at the middle as at the pole. Such an isolated half exchanges nothing with the other half, so its sources vanish and its profile is a true steady state. Second, a starting profile for the whole cell is made of two of these isolated halves, joined at the middle. Each half has the amounts that the point of the plane gives it. From this start, the solver finds the coupled solution, in which the two halves exchange proteins through the middle. It finds the profile and the four sources together. Each solution found then serves as the starting profile at the neighbouring points. Step by step, the solutions cover the plane. A solution is kept if it is positive everywhere. Two solutions at the same point count as one when their profiles differ by less than 10^−3^. A solution is named by the shape of its two halves, read on the solution itself.

From each solution, we read the flux *J*_*α*_ of each quantity through the middle, counted from left to right. It is given by the sources, and it sets how fast the point moves on the plane:

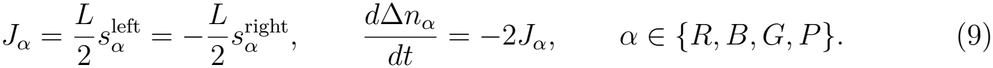

As a check, this flux is compared with the one read from the slope of the profiles at the middle, and the two must agree.

#### Nullclines and fixed points

Equation (9) gives a velocity at each point of the plane. We draw it as arrows of equal length, which show its direction only. A nullcline is a line where one coordinate stops changing: ΔRomR or ΔMglB for *M. xanthus*, ΔGEF or ΔPAK for *S. pombe*. The velocity is known only at the points of the grid, where the quasi-steady states are computed. A nullcline is drawn as the continuous line where one component of the velocity is zero, placed between the grid points by linear interpolation. A fixed point is a crossing of the two nullclines. There, both fluxes through the middle vanish, so the four sources vanish too. The solution is then a steady state of the PDE model, and not only of the halves at fixed amounts. A crossing drawn between grid points is an estimate of such a point, at the resolution of the grid. For *M. xanthus*, the stability of a fixed point is read from the 2 × 2 Jacobian of the velocity on the plane, estimated by finite differences between neighbouring grid points and evaluated at the crossing. The fixed point is stable when both eigenvalues have a negative real part, unstable when both have a positive real part, and a saddle otherwise. This classifies the reduced flow on the plane, not every spatial perturbation of the PDE model. For the fission yeast model, the steady states and their stability are also computed from the PDE model to be exact. The steady-state equations of Eq. (5), with the two total amounts imposed, are solved by Newton’s method. Their stability is given by the eigenvalues of the Jacobian of the spatially discretized model, restricted to perturbations that conserve both totals. A steady state is counted unstable when an eigenvalue has a real part above 10^−4^, and Fig. S4 gives the number of such eigenvalues.

For some parameters, two different profiles fall on the same point of the plane: the amounts in each half are the same, but they are placed differently inside the halves. To separate them, we add a third axis,

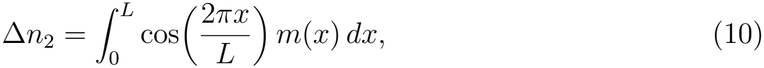

where *m* is the membrane variables: *u* for *S. pombe* and *b*_*m*_ for *M. xanthus*. The third axis says where these membrane proteins sit: Δ*n*_2_ is positive when they gather at the poles, negative when they gather in the middle of the cell, and zero when they are uniform. It is the amplitude of the second Fourier mode of the membrane profile, as in the mode expansion of Brauns et al.^8^

#### Phase planes assuming two well-mixed boxes

For comparison, we also build the plane of Brauns et al.^20^, where each half of the cell is one well-mixed box. Each box sits at its local reactive equilibrium, the uniform steady state 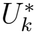 at the amounts the point of the plane gives that half. At every point of our planes this equilibrium is unique and stable. The boxes exchange each variable at the rate 𝒟_*i*_ = *π*^2^*D*_*i*_*/*(2*L*^2^), which gives the flux through the middle 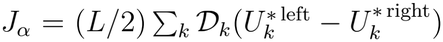, summed over the variables that hold *α*. Nullclines and fixed points are then found as for the quasi-steady states. The rate sets only the time scale: the directions, nullclines, fixed points and the path of the limit cycle do not depend on it. For Fig. S2B, the flux of the PDE model through the middle is read from the slopes of the simulated profiles at *x* = *L/*2, *J*_*α*_ = − Σ _*k*_ *D*_*k*_*∂*_*x*_*U*_*k*_.

### 4.5 Simulations of the PDE model

The PDE model is simulated in time, with no-flux at the poles. For *M. xanthus*, this is done by MATLAB pdepe, with the spatial discretisation of Skeel and Berzins^40^. For *S. pombe*, it is done by second-order central differences on a uniform grid. The fast cytosolic diffusion makes these equations stiff, so they are integrated in time with MATLAB ode15s, an implicit solver that adapts its time step and its order, up to five^41^ (deterministic runs; see below for noisy runs). In the simulations that contain only one mass-conserved protein (Fig. 1F, G), total RomR *M*_*R*_ or total PAK *M*_*P*_ is set to zero. A simulation starts from a quasi-steady state (except in Fig. 2C, D), at one point of the plane. At each time, the two coordinates of the simulated profile are computed with Eq. (7), and the simulation is drawn on the plane as a trajectory. Its profiles can then be compared with the quasi-steady states computed at the same points of the plane.

To add noise to the *S. pombe* model, we closely follow the framework of Dao et al.^42^ Independent noise fields *η*_*s*_(*x, t*), with their spatial mean removed 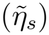, enter the equations of the two membrane variables, *u*_*s*_ ∈ {*u, q*} (Eq. 11).

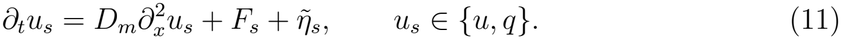

Here, *F*_*s*_ is the reaction term of *u*_*s*_ in Eq. (5). Each *η*_*s*_ is an Ornstein-Uhlenbeck process, such that fluctuations persist for finite time and are uncorrelated in space. They are defined by

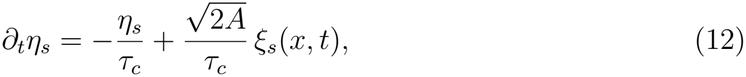

where *ξ*_*s*_ is unit Gaussian white noise. This gives stationary correlations

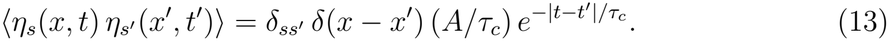

where

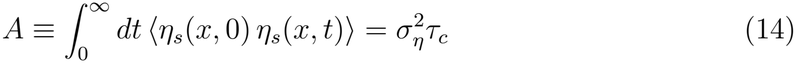

is the integrated noise strength. We fix *τ*_*c*_ = 1, *A* = 0.001. The equations are integrated with an unsplit Crank-Nicolson scheme, with nonlinear reaction terms handled by fixed-point iteration. The noise is advanced by Euler-Maruyama and averaged between the beginning and end of each time step. The mass of protein is adjusted evenly across the domain to compensate for the noise, such that total GEF and PAK are conserved at every timestep. Our implementation is motivated by the dilution effect of membrane proteins by exocytosis, as described in Chiou et al.^9^, which could produce persistent fluctuations of this kind. Alternative implementations do not qualitatively affect results.

### 4.6 Segmentation and Soft-Boundary Classification

Fluorescence films had 101 frames at 12-second intervals. Every frame of every film was segmented with Cellpose 3^43^ and a model we trained in the Cellpose interface^44^ on hand-annotated fission-yeast images from the same microscope. Images were segmented as a single grayscale channel with an expected cell diameter of 80 pixels. All other settings were Cellpose defaults. Tracking was performed through the standard overlapping method. Every track was inspected in a custom review tool. Errors were corrected by hand, and tracks that could not be fixed were excluded.

Fluorescence was assigned to cell compartments with an expectation–maximization (EM) pixel-mixture model that extends the one used for nuclear localization^45^. As there, cytoplasmic pixel intensities follow a Gaussian distribution and brighter compartments a uniform one. Each pixel is assigned to compartments softly, by its posterior probability, and a compartment’s intensity is the probability-weighted mean of pixel intensities. Here, each compartment also has a spatial term relative to the cell outline, which separates the two cell poles, the nucleus and the mid-cell cortex. The polarity signal at each pole was the pole intensity minus the cytoplasmic intensity. Poles kept their identity through a film by matching them to the first frame’s poles.

## Data and code availability

- Data: the microscopy data reported in this paper are available from the lead contact upon request.
- Code: https://github.com/JChiouLab/PhaseAtlasAnalysis
- Any additional information required to reanalyze the data reported in this paper is available from the lead contact upon request.

This study did not generate new materials. Requests for further information and resources should be directed to and will be fulfilled by the lead contact, Jian-geng Chiou.

## Acknowledgments

We thank Kuo-An Wu, Keita Kamino, Wei-Hsiang Lin, and Sheng-hong Chen for fruitful discussions. We thank Maitreyi Das and I-Ju Lee for fission yeast strains and technical support. We thank the Academia Sinica Advanced Optics Microscope Core Facility for microscope imaging technical support. The core facility is funded by Academia Sinica Core Facility and Innovative Instrument Project (AS-CFII-114-A3). This work is funded by the National Science and Technology Council, Taiwan under grant 112-2628-B-001-016- awarded to J.-G. Chiou and by Academia Sinica grant AS-PD-11401-L18 awarded to I. S. Hsu.

## Author contributions

Conceptualization, J.-G.C., W.-H.W., J.-B.S., and C.H.; methodology, J.-G.C., W.-H.W., J.-B.S., and C.H.; software, J.-G.C., J.-B.S., C.H., and I.S.H.; formal analysis, J.-G.C., W.-H.W., J.-B.S., C.H., and I.S.H; investigation, K.-Y.L., W.-H.W., and I.S.H.; visualization, J.-G.C.; writing – original draft, all authors; writing – review & editing, all authors; supervision, J.-G.C.; project administration, J.-G.C.; funding acquisition, J.-G.C. and I.S.H.

## Declaration of generative AI and AI-assisted technologies

During the preparation of this work, the authors used Claude (Anthropic) in order to suggest corrections and alternative wordings for sentences written by the authors. The authors wrote every section themselves and chose, edited or rejected each suggestion. Claude Opus 5.5 and Claude Fable 5.1 (Anthropic) were also used to write the Phase Atlas solver, parts of the analysis and plotting code, as described in the Methods. Codex Sol 6.1 (OpenAI) was used to validate the code. The authors reviewed, ran and checked all code. After using these tools, the authors reviewed and edited the content as needed and take full responsibility for the content of the published article.

## Supplementary material

Figures S1–S5 are in the supplementary PDF.

**Movie S1. The limit cycle of the fission yeast model alternates between two sheets of the phase atlas**. Left: the phase atlas of Fig. 3B, rotating from the view of Fig. 3B to the side view of Fig. 3C. Black line: the limit cycle, with its projection on the plane below. Red dot: the current state of the simulation, and its projection. Top right: profiles of *u* (dark red) and *q* (blue) along the cell at the current time. Dotted line: the middle of the cell. Bottom right: maximum *u* in the right half (solid) and left half (dashed), as in Fig. 3E. Red dot: the current time. The movie covers five periods of the oscillation (23.5 minutes).

