## Supplementary Figures S1-S5 for "Phase atlas geometry of reaction-diffusion systems underlies cell polarity transitions"

Wang, Saulnier, Hinds, Hsu, Lin and Chiou. Supplementary information: Figures S1–S5.

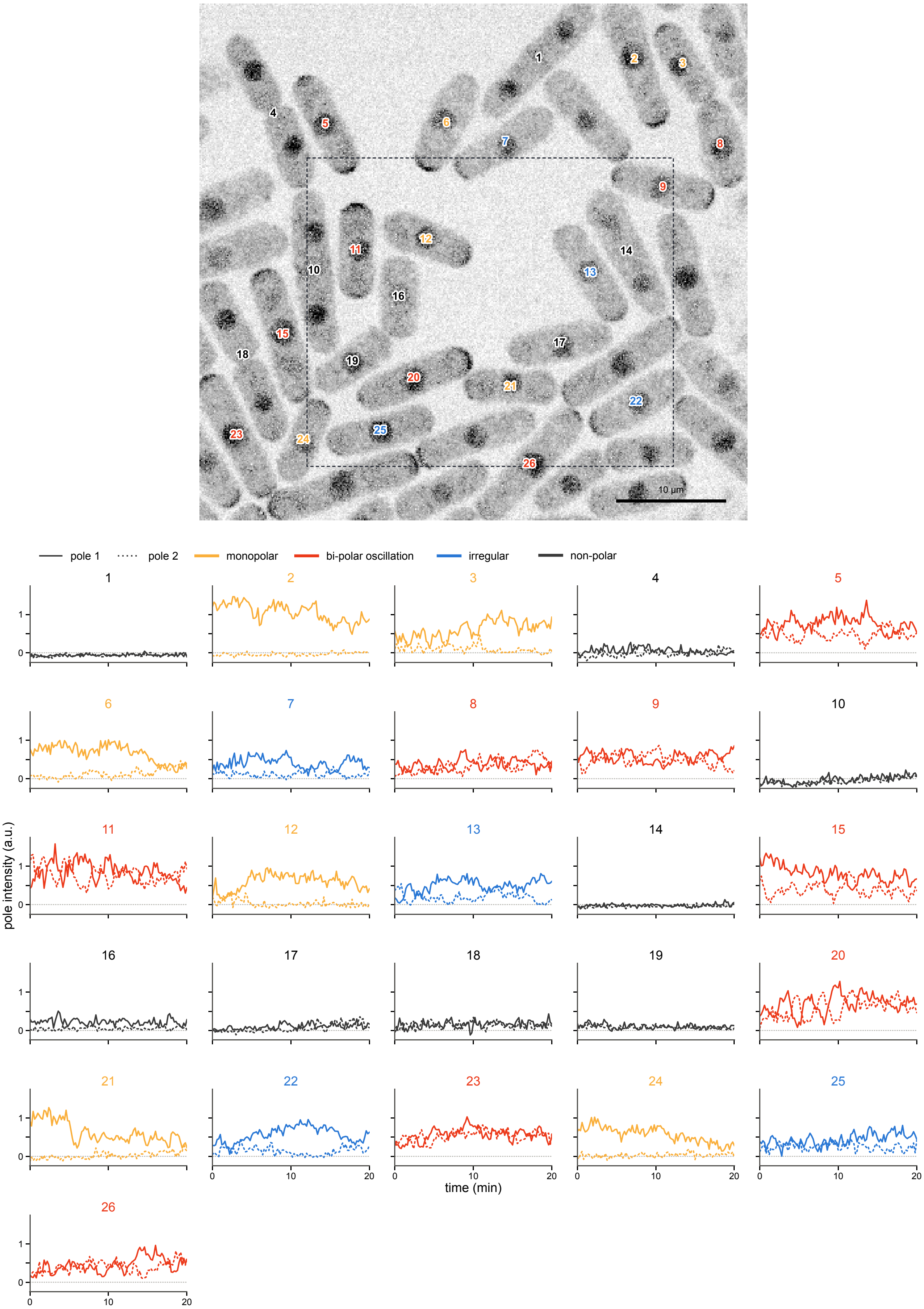


**Figure S1. Monopolar, oscillatory and cells with irregular dynamics coexist in the same field of view.** More unsynchronized fission yeast population expressing the active Cdc42 probe CRIB-3×GFP, imaged every 12 seconds for 20 minutes (Methods). Top: the field of Fig. 1C at t = 10 minutes, with inverted intensity. Numbers: the 26 cells that are tracked throughout the movie and lie entirely within the field. Bottom: pole intensities of each numbered cell, as in Fig. 1C. Solid line: pole 1. Dotted line: pole 2. Colors: monopolar (yellow), oscillatory (red), irregular (blue) and non-polar (black) cells. The non-polar cells are going through (or have just gone through) cell division and not at the cell cycle stage where polarity establishes at the poles. Dashed box: the region shown in Fig. 1C. Cells 21, 20 and 13 are cells i, ii and iii of Fig. 1C.

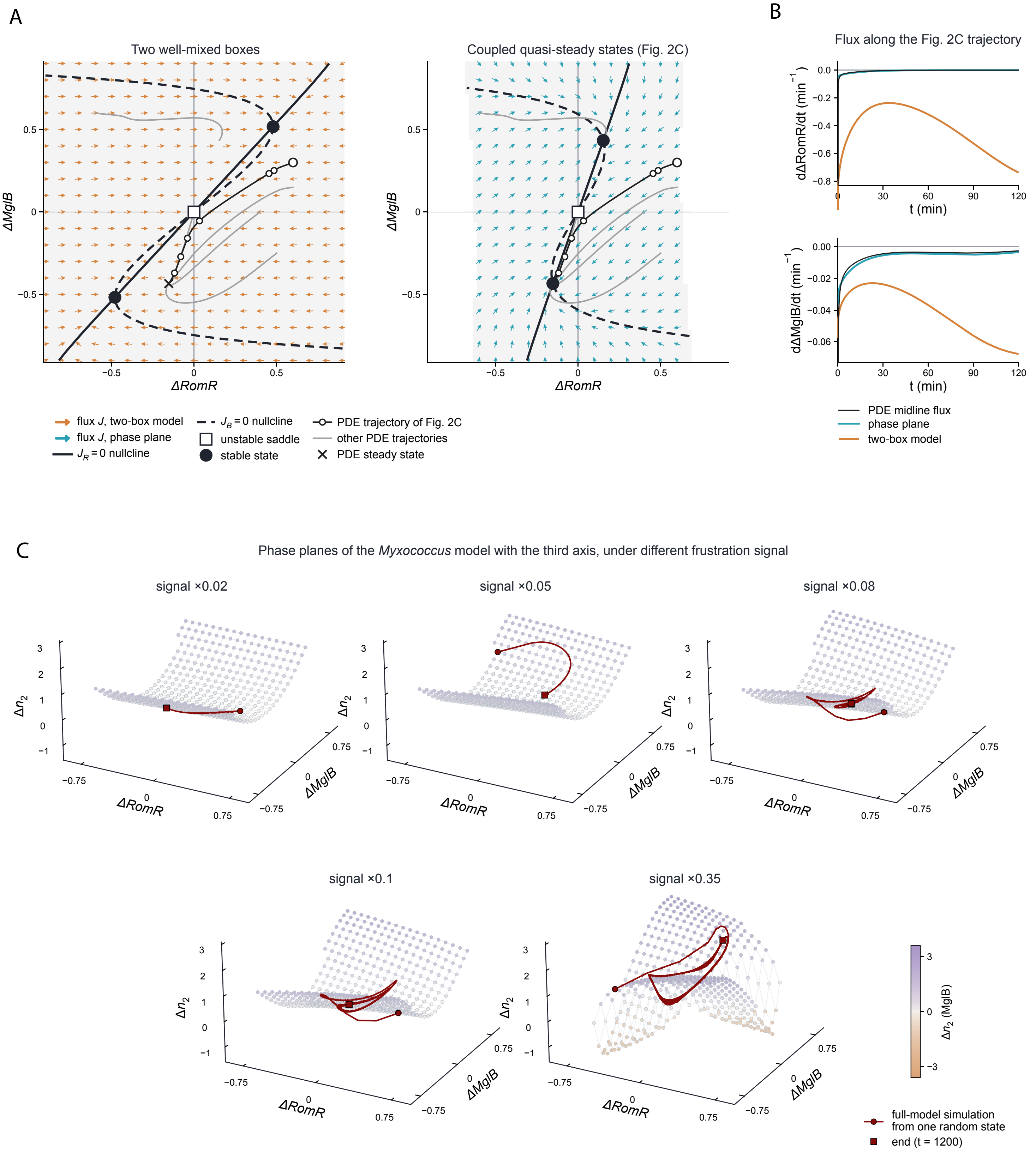


**Figure S2. Validation of the *Myxococcus xanthus* phase planes.** (**A**) Comparison of the phase plane of two well-mixed boxes and the phase atlas with the identical parameters at frustration signal ×0.02. Left: the phase plane of two well-mixed boxes[S1] in the coordinates of Fig. 2C. Each half is one box at local equilibrium, and the boxes exchange proteins at the rate $\pi^2 D/(2L^2)$ of Brauns et al. Brown arrows: the directions of the flux J. Solid and dashed lines: JR = 0 and JB = 0 nullclines. Filled circles: stable states. Open square: unstable saddle. Black line with open circles: the simulation of Fig. 2C, at the times of Fig. 2D. Grey lines: other PDE-model simulations. Crosses: steady states of the PDE model. Right: the phase plane of Fig. 2C, with the same simulations. (**B**) The flux through the middle along the simulation of Fig. 2C, for RomR (top) and MglB (bottom): the PDE model (black), the phase plane (cyan) and the two-box model (brown). After the first minute, the phase plane follows the PDE model, and the two-box model overestimates the flux about a hundredfold. (**C**) The phase planes of Fig. 2E with a third axis, $\Delta n_2$, computed on membrane MglB (Methods). Each dot is a quasi-steady state, colored by its $\Delta n_2$ (color bar): orange, the membrane proteins gather in the middle of the cell; purple, they gather at the poles. Dark red line: a simulation of the PDE model started from the quasi-steady state at one random point. Circle: the start. Square: the end, at t = 1200 minutes.

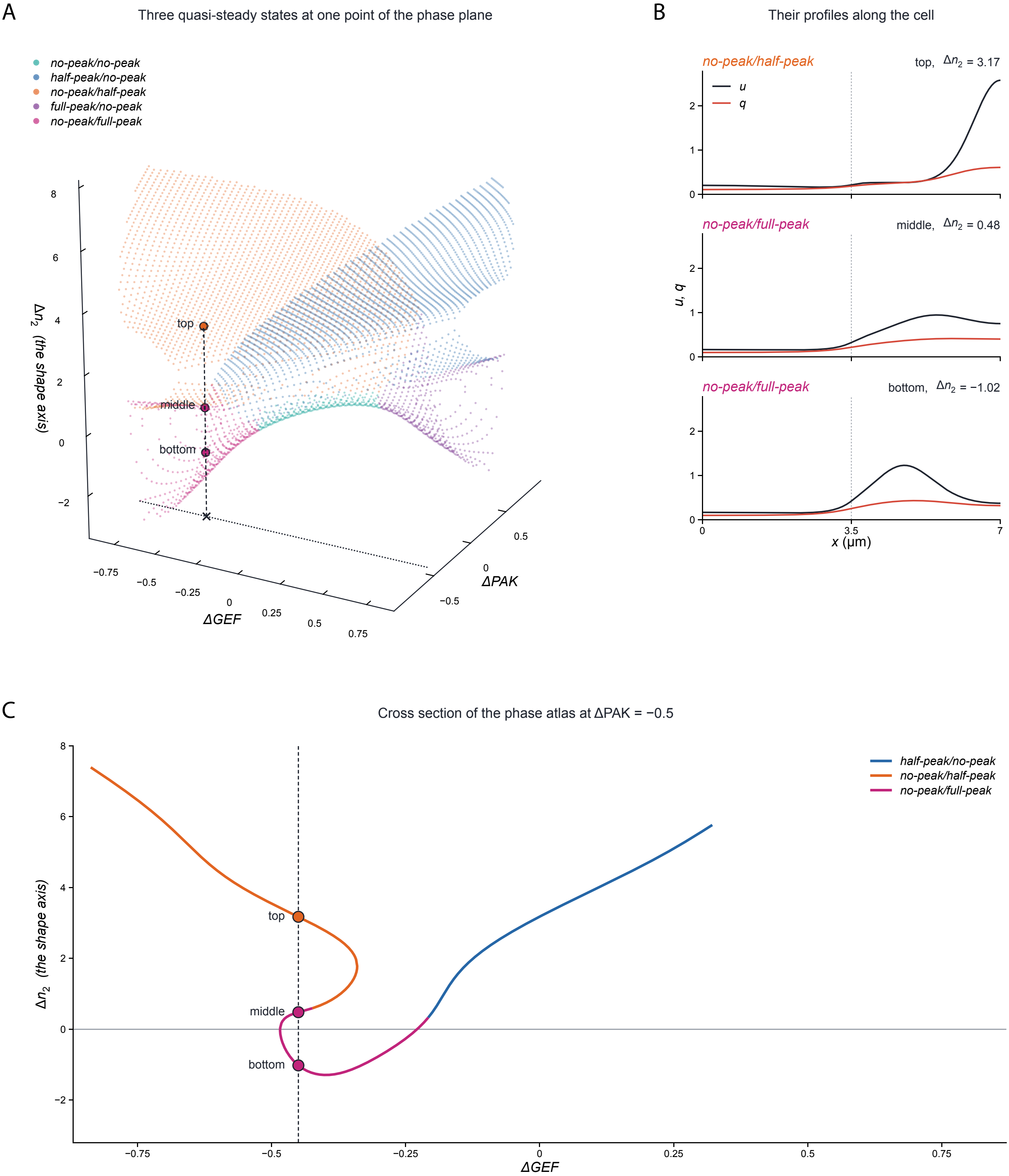


**Figure S3. Folding of the fission yeast phase plane.** (**A**) The phase atlas of Fig. 3B. The vertical line indicates the same point of the plane and meets three coexisting quasi-steady states (top, middle, bottom). The three states have the same protein amounts in each half and differ only in the shape axis $\Delta n_2$. Sheet colors are as in Fig. 3A. (**B**) Profiles of the membrane complexes $u$ (black) and $q$ (red) along the cell for the three states in (A). (**C**) The cross section of the atlas at $\Delta\mathrm{PAK} = -0.5$. The curve folds twice, and three states coexist between the folds ($\Delta\mathrm{GEF}$ from $-0.48$ to $-0.34$). Circles: the three solutions in (A) and (B).

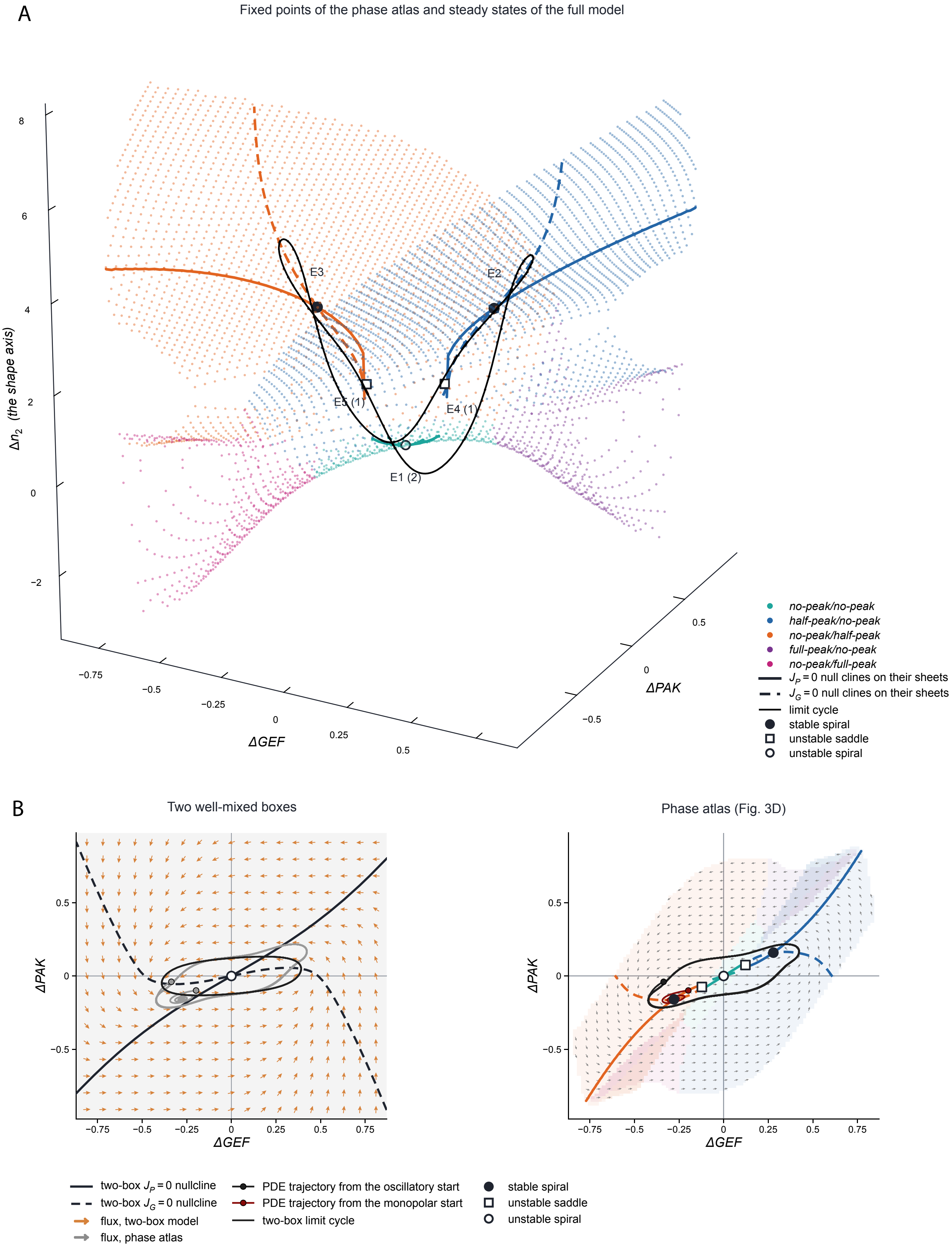


**Figure S4. The fixed points of the fission yeast phase atlas are steady states of the PDE model, with the same stability.** (**A**) The phase atlas of Fig. 3B, with the $J_{\mathrm{P}} = 0$ (solid) and $J_{\mathrm{G}} = 0$ (dashed) nullclines of each sheet, and the limit cycle of the PDE model (black). Markers: the five steady states of the PDE model, computed directly from the PDE model (Methods), at their own ΔGEF, ΔPAK and $\Delta n_2$. Filled circles: the stable spirals E2 and E3. Open squares: the saddles E4 and E5. Open circle: the unstable spiral E1 at the center. Numbers in brackets: the number of unstable eigenvalues. Each steady state lies where the two nullclines of its sheet cross. The five fixed points of Fig. 3D are therefore steady states of the PDE model, with the same stability. (**B**) Comparison of the phase plane of two well-mixed boxes and the phase atlas with the identical parameters of Fig. 3. Left: the phase plane of two well-mixed boxes[S1]. Its nullclines (black) cross only at the center, an unstable spiral (open circle), and the two-box model has a limit cycle (black). Grey lines: the two PDE-model simulations of Fig. 3B, from their starts (dots). Right: the phase atlas of Fig. 3D, with the oscillatory (black) and monopolar (dark red) simulations. The two stable spirals that hold the monopolar state are absent from the two-box model.

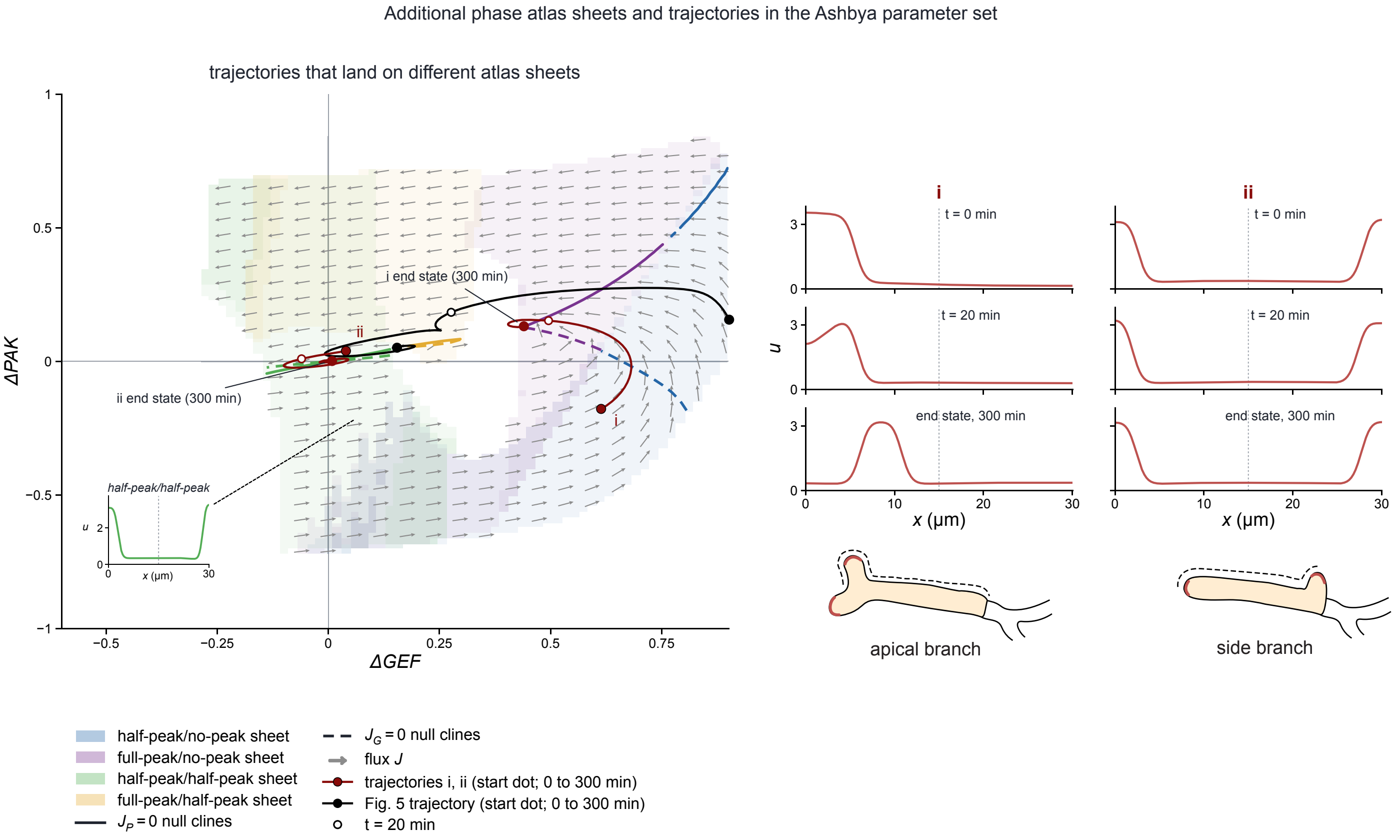



**Figure S5. Additional phase atlas sheets and trajectories in the *Ashbya gossypii* parameter set.** Left: four sheets of the partial phase atlas superposed: *half-peak/no-peak* (blue), *full-peak/no-peak* (purple), *full-peak/half-peak* (gold) and *half-peak/half-peak* (green). Cell length: 30 μm (Methods). Arrows, nullclines and colored areas are as in Fig. 5C. Inset: a representative $u$ profile on the *half-peak/half-peak* sheet, at the point marked by the dashed line; dotted line, the middle of the cell. Lines: three simulations of the PDE model, run for 300 minutes, started on the *half-peak/no-peak* sheet (i, dark red) or on the *half-peak/half-peak* sheet (ii, dark red), and the simulation of Fig. 5C (black). Filled circles: the starts and the end states. Open circles: t = 20 minutes. Right: profiles of $u$ along the cell at t = 0, 20 and 300 minutes for simulations i (left) and ii (right). The profiles of the Fig. 5C simulation are in Fig. 5D. Dotted line: the middle of the cell. (i) The peak at the left pole moves into the interior of the left half, and the profile ends with the *full-peak/no-peak* shape, resembling an apical branch (ii) Both polar peaks persist, and the simulation settles close to the symmetric *half-peak/half-peak* state, resembling a side branch.
